# Galectin 8 restricts enterovirus entry through a two-isoform, ATG7-independent mechanism *in vitro* and limits viral dissemination in mice

**DOI:** 10.64898/2026.12.06.771708

**Authors:** Alexandra I. Wells, Erick R. Perez, Marley C. Caballero Van Dyke, Joshua Menard, Kevin Harten-bower, Cole C. Moore, Ze Yu, Chao Xing, John W. Schoggins

## Abstract

Interferon is essential for controlling viral infection and limiting pathogenesis. While mice are the most broadly used animal model to study viral pathogenesis, these models often ablate type I interferon signaling, underscoring the importance of murine interferon-induced genes in viral control. Here, using an interferon-based genome-wide CRISPR screen in mouse cells, we show that galectin 8 (*Lgals8*) is an antiviral effector against the human enterovirus coxsackievirus B3 (CVB3). Human galectin 8 also inhibits multiple enteroviruses, and this activity requires co-expression of both human galectin 8 isoforms, each of which must retain glycan-binding capacity. Mechanistically, galectin 8 restricts CVB3 entry, but does so independently of NDP52 and ATG7, in contrast to its established role in the autophagic clearance of other pathogens. In an oral infection model in mouse pups, loss of galectin 8 results in increased CVB3 burden in the gastrointestinal tract and dissemination to secondary organs. These findings support a potentially unique antiviral mechanism for galectin 8 and establish a *Lgals8* knockout model to study enterovirus infection *in vivo* without ablation of type I interferon.

## Introduction

The mammalian innate immune response is essential for protection against viral infections^1,2^. Interferons (IFNs) are cytokines that elicit the expression of hundreds of interferon-stimulated genes (ISGs)^3,4^. Significant progress has been made in understanding antiviral ISG effector mechanisms in humans and non-human primates. Several studies have used either siRNA depletion, ectopic expression, CRISPR activation, or CRISPR-Cas9 knockout approaches to identify antiviral factors^3,5-8^. However, knowledge of antiviral ISG effectors in other species is limited, especially in mice. For many viruses, pathogenesis cannot be established in mice unless the interferon system is ablated, often causing lethal infection^9-18^. This underscores the importance of murine ISGs, and the potential for these genes to serve as critical barriers to infection.

One virus that is particularly well characterized in mouse models is coxsackievirus B3 (CVB3), an enterovirus in the *Picornaviridae* family. Enteroviruses are non-enveloped positive sense single-stranded RNA viruses that enter cells through receptor-mediated endocytosis^19^. This triggers a conformational change in the viral capsid to allow for viral RNA release into the cytoplasm where replication occurs^20-24^. Following replication, enteroviruses mainly escape from the host cell by lytic release^25-27^. Although CVB3 can establish infection in immunocompetent mice through intraperitoneal infection, oral inoculation generally results in limited disease^28,29^. Previous studies have shown that type I IFN signaling is an important barrier to viral dissemination from the intestine following inoculation by the oral route^9,29^. Other factors include sex and microbiome composition^29-34^. Additionally, mice with defective type I IFN signaling have greater CVB3-induced damage to liver and heart^35-37^. These studies suggest that ISGs restrict CVB3 infection and pathogenesis in mice. However, the identity of these mouse genes is not well defined.

To address this gap, we used an interferon-based CRISPR-Cas9 screening approach in mouse cells and identified *Lgals8*, encoding galectin 8, as an antiviral ISG that inhibits CVB3 and other enteroviruses. Galectins are an evolutionarily conserved family of carbohydrate binding proteins that recognize β-galactoside containing glycans and have diverse functions, including cell adhesion, immune regulation, inflammation, autophagy, and host defense^38-41^. All family members contain a conserved carbohydrate recognition domain (CRD)^41^, and are sorted into one of three groups: prototype galectins, chimera type galectins, or tandem repeat galectins. Tandem repeat galectins contain two CRDs connected by a peptide linker^41^. Several galectins have been implicated in pathogen restriction, most notably galectin 8^42-47^. Galectin 8 functions as a sensor of endosomal and lysosomal membrane damage by recognizing luminal glycans that become exposed to the cytoplasm upon membrane disruption^42^. For example, when *Salmonella enterica* serovar Typhimurium (*S*. Tm) containing vacuoles become damaged, galectin 8 senses exposed glycans and recruits NDP52, which shuttles the vacuole to the autophagy machinery for degradation^42,48^. Other bacterial pathogens that are sensitive to galectin 8 mediated suppression are *Shigella flexneri, Listeria monocytogenes, Escherichia coli O86*, and *Mycobacterium tuberculosis*^42,47,49^. Galectin 8 also senses exposed glycans on endosomes and inhibits mTORC1 signaling to promote autophagic clearing of *Mycobacterium tuberculosis*^50^. Similar inhibitory mechanisms have been implicated for viruses, including Kaposi’s sarcoma-associated herpesvirus (KSHV) and a protein VI-mutated adenovirus that cannot evade autophagic sequestration^45,51^. In contrast, galectin 8 enhances HIV-1 and HIV-2 infection by binding to virion associated glycans and facilitating attachment to the host cell^46^. Here, we show that galectin 8 inhibits CVB3 independently of NDP52 or the canonical macroautophagy factor ATG7. In human cells, two isoforms of galectin 8 predominate, and both must be co-expressed for antiviral function. In mice, loss of galectin 8 resulted in increased CVB3 replication in the intestine and peripheral tissues when mice were inoculated by the oral route. Galectin 8 knockout intestinal organoids were also more susceptible to CVB3, indicating that galectin 8 is a key restriction factor in intestinal epithelial cells.

## Results

### CRISPR-Cas9 knockout screen identifies Galectin 8 as an antiviral factor against enteroviruses

To identify genes that regulate the interferon (IFN) response to enteroviruses in mice, we performed a genome wide CRISPR-Cas9 knockout screen in mouse embryonic fibroblasts (MEFs) against a model enterovirus, coxsackievirus B3 (CVB3). *Irf3/5/7* knockout MEFs (herein *Irf3/5/7* KO MEFs) were chosen as they do not make their own IFN but will respond to IFN treatment^52^. We expressed the human coxsackievirus and adenovirus receptor (CAR) to render MEFs highly susceptible to infection. Cells expressing the Brie genome-wide CRISPR knockout library were treated with a suppressive dose of 1000 U/mL IFNβ, followed by infection with CVB3 expressing a GFP reporter (CVB3-GFP). GFP positive cells were collected and sequenced to determine enriched single guide RNAs (sgRNAs) (Figure 1A). The screen yielded multiple potential hits, including IFN signaling components *Ifnar1, Ifnar2, Stat1, Irf9*, and *Jak1*, as expected (Figure 1B). To correlate CRISPR screen hits with ISGs induced in this experimental system, we treated *Irf3/5/7* KO MEF with 1000 U/mL IFNβ and performed bulk RNA sequencing (Figure 1C). We overlaid the ISG list, based on log_2_FC > 1 and P_adj_< 0.05 of protein coding genes, with genes that met a P < 0.02 cutoff in the CRISPR screen. This narrowed the potential screening hits from over 375 to 12 (Figure 1D). The overlapping genes were all modestly induced with IFNβ treatment (Figure 1E). We selected *Lgals8, Tapbp*, and *Trim69* for validation and included *Irf9* and a scrambled sgRNA as controls. These genes were silenced using a dual sgRNA CRISPR-Cas9 approach. At a suppressive dose of IFNβ in the control cells, both *Irf9-* and *Lgals8-*targeted cells had higher levels of infection (Figure 1F). *Tapbp* and *Trim69* did not validate in this assay. As *Lgals8* was appreciably induced by IFNβ with log_2_FC of 2.4 in these cells and is modestly induced by IFN in diverse mammals^53^, we chose it for additional studies.

**Figure 1:**
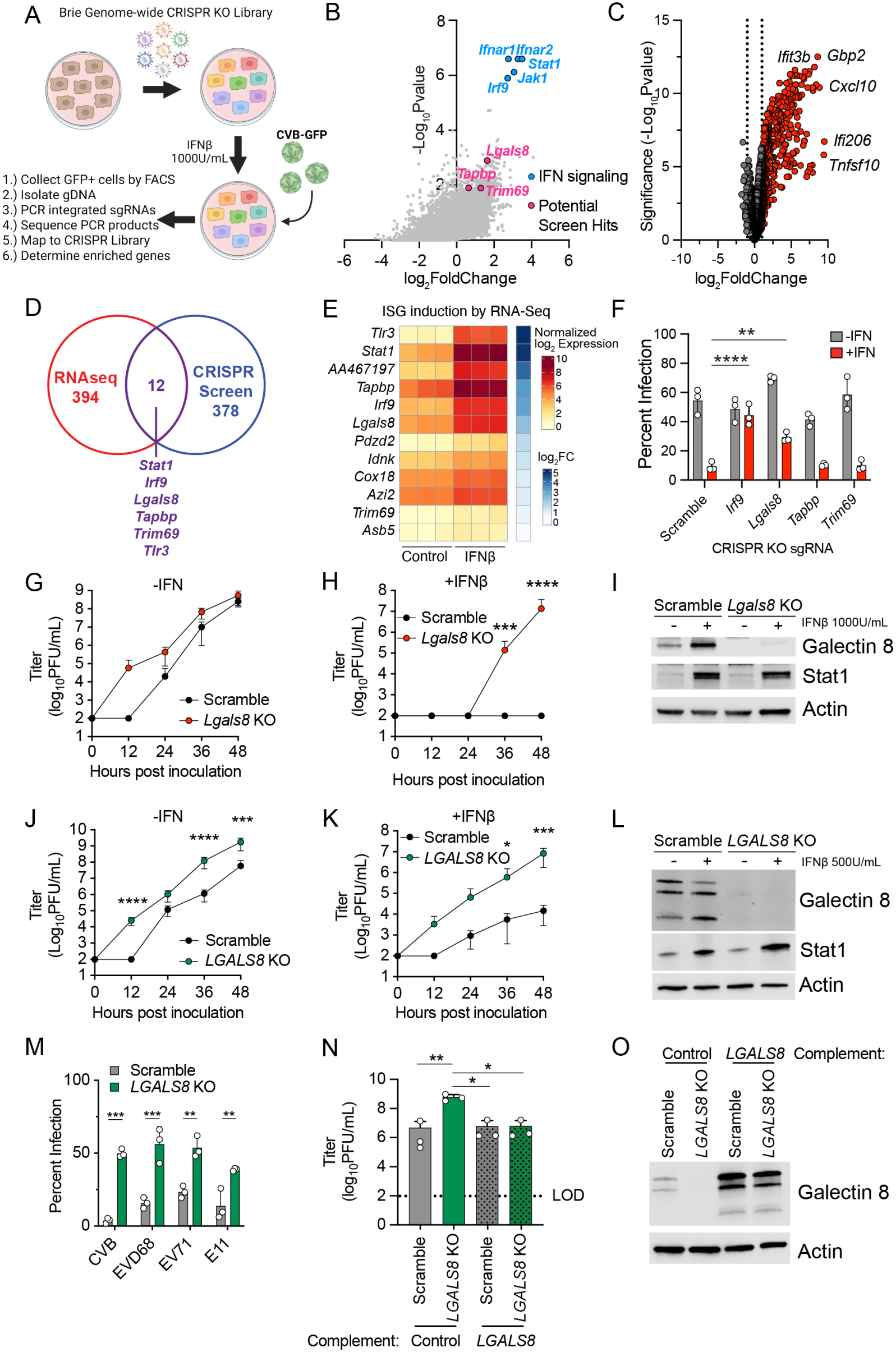
CRISPR-Cas9 knockout screen identifies Galectin 8 as an antiviral factor against enteroviruses. **(A)** Schematic representation of *Irf3/5/7* KO MEF transduced with the Brie genome-wide CRISPR KO library, followed by treatment with 1000U/mL of IFNβ for 24hrs, then infected with CVB-GFP. GFP positive cells were sorted by FACS and lysed, genomic DNA was extracted, and PCR was performed to determine enriched guide RNAs. Graphic generated with Biorender. **(B)** Volcano plot of gene enrichment for the CRISPR screen (MAGeCK analysis; n=3 biological replicates). **(C)** RNA sequencing of *Irf3/5/7* KO MEF treated with 1000U/mL of IFNβ for 6hrs (n=3 biological replicates). **(D)** Venn diagram of the overlap of RNAseq (log_2_ fold change > 1; P_adj_ value < 0.05) and CRISPR screen hits (p value < 0.05). **(E)** Heatmap of overlapping ISGs from the CRISPR screening hits. Shown as normalized log_2_ expression and log_2_ fold change of treatment versus control on the right. **(F)** CRISPR-Cas9 knockout validation of overlapping hits with CVB-GFP for 8hrs. **(G)** *Irf3/5/7* KO MEF scramble or *Lgals8* KO cells infected with CVB3 at an MOI of 0.001 for the time points indicated. **(H)** *Irf3/5/7* KO MEF scramble or *Lgals8* KO cells treated with 1000U/mL of IFNβ for 24hrs followed by infection of CVB3 at an MOI of 0.001 for the time points indicated. **(I)** Western blots of lysates of *Irf3/5/7* KO MEF scramble or *Lgals8* KO cells treated with 1000U/mL of IFNβ for 24hrs. **(J)** A549 scramble or *LGALS8* KO cells infected with CVB3 at an MOI of 0.1 for the time points indicated. **(K)** A549 scramble or *LGALS8* KO cells treated with 500U/mL of IFNβ for 24hrs followed by infection with CVB3 at an MOI of 0.1 for the time points indicated. **(L)** Western blots of lysates of A549 scramble or *LGALS8* KO cells treated with 500U/mL of IFNβ for 24hrs. **(M)** A549 scramble or *LGALS8* KO cells infected with CVB3-GFP (MOI 0.1, 72hrs), EVD68 (MOI 1, 72hrs), EV71 (MOI 1, 24hrs), E11 (MOI 1, 24hrs) followed by staining with dsRNA (J2) and quantification by flow cytometry. **(N)** A549 scramble or *LGALS8* KO complemented with either an empty control or Galectin 8 containing vectors followed by infection with CVB3 at an MOI of 1 for 72hrs. **(O)** Western blots of lysates of A549 scramble or *LGALS8* KO complemented with either an empty control or Galectin 8 containing vectors. Graphs represent the mean with error bars representing standard deviation. Two-way ANOVA with Dunnett’s test comparing each group to the scramble control, n=3 biological replicates (F, G, J, K, M) or One-way ANOVA with Tukey’s multiple comparison test, n=3 biological replicates (N).

We next examined replication kinetics of non-reporter CVB3 in *Lgals8-*targeted *Irf3/5/7* KO MEF cells. In the absence of IFNβ, CVB3 replication in *Lgals8*-targeted cells was modestly higher than control cells at each time point, but this did not reach statistical significance (Figure 1G). In IFNβ treated cells (Figure 1H), virus was not detected in control cells at any time point and reached 1e7 plaque-forming units (PFU) per mL at 48 h in *Lgals8*-targeted cells (Figure 1H). We confirmed via western blot that galectin 8 was partially depleted in these cells (Figure 1I).

Since galectin 8 is conserved between mouse and human, we tested whether human galectin 8 could inhibit CVB3 using a similar CRISPR-Cas9 approach to silence *LGALS8* in human A549 cells. Viral growth curves showed multi-log increases in *LGALS8*-targeted cells relative to control in the absence and presence of IFNβ (Figure 1J & 1K). Next, we sought to determine whether the antiviral activity of galectin 8 was specific to CVB3 or extended to other enteroviruses, as well as RNA and DNA viruses from other families. We found that *LGALS8*-targeted cells exhibited higher levels of infection for all the enteroviruses we tested, including CVB3, Enterovirus D68 (EVD68), Enterovirus A71 (EV71), and Echovirus 11 (E11) (Figure 1M) but not for several other RNA or DNA viruses (Supp Fig 1A). Finally, we complemented the *LGALS8*-targeted cells with either an empty control vector or human *LGALS8* and found that the increase in CVB3 titers in the *LGALS8*-targeted cells was rescued to control levels when galectin 8 was overexpressed (Figure 1N & 1O). Together, these data identify galectin 8 as a bona fide antiviral effector against multiple enteroviruses.

### Galectin 8 inhibits CVB3 at a post-binding entry step

According to NCBI and UniProt, human *LGALS8* (Gene ID: 3964) has at least four transcript variants, which encode two unique proteins; however, other studies have noted up to six protein isoforms^54-59^. Therefore, to perform mechanistic studies, we used CRISPR activation (CRISPRa) to express native *LGALS8* transcripts from the genomic locus, as opposed to ectopic expression of an individual isoform. When we used CRISPRa to either activate IFNβ as a control or *LGALS8*, CVB3 replication was significantly decreased compared to the nontargeting control (Figure 2A). Using a cold binding assay followed by plaque assay to quantify bound virions, we observed no difference between nontargeting, IFNβ, or *LGALS8*-CRISPRa cells on binding (Figure 2B). Next, we transfected *in vitro* transcribed CVB3 infectious viral RNA into the CRISPRa cells to measure replication when entry is bypassed. While IFNβ-CRISPRa cells had less viral particle production over time, *LGALS8*-CRISPRa cells did not exhibit any differences compared to nontargeting-CRISPRa cells (Figure 2C). To test whether galectin 8 impacts primary translation of incoming viral RNA or replication, we used a WT CVB3 subgenomic replicon or an RNA dependent RNA polymerase (RdRP) mutant (3D-GDDmut) replicon expressing a Renilla luciferase (RLuc) reporter^60^. Replicon RNA was transfected and RLuc activity was measured over a time course. Similar to the RNA bypass experiment, *LGALS8*-CRISPRa cells did not exhibit different levels of RLuc relative to control cells (Figure 2D & 2E). These data support a model in which galectin 8 inhibits CVB3 entry, after viral binding but prior to viral primary translation and replication, as reported previously^61^.

**Figure 2:**
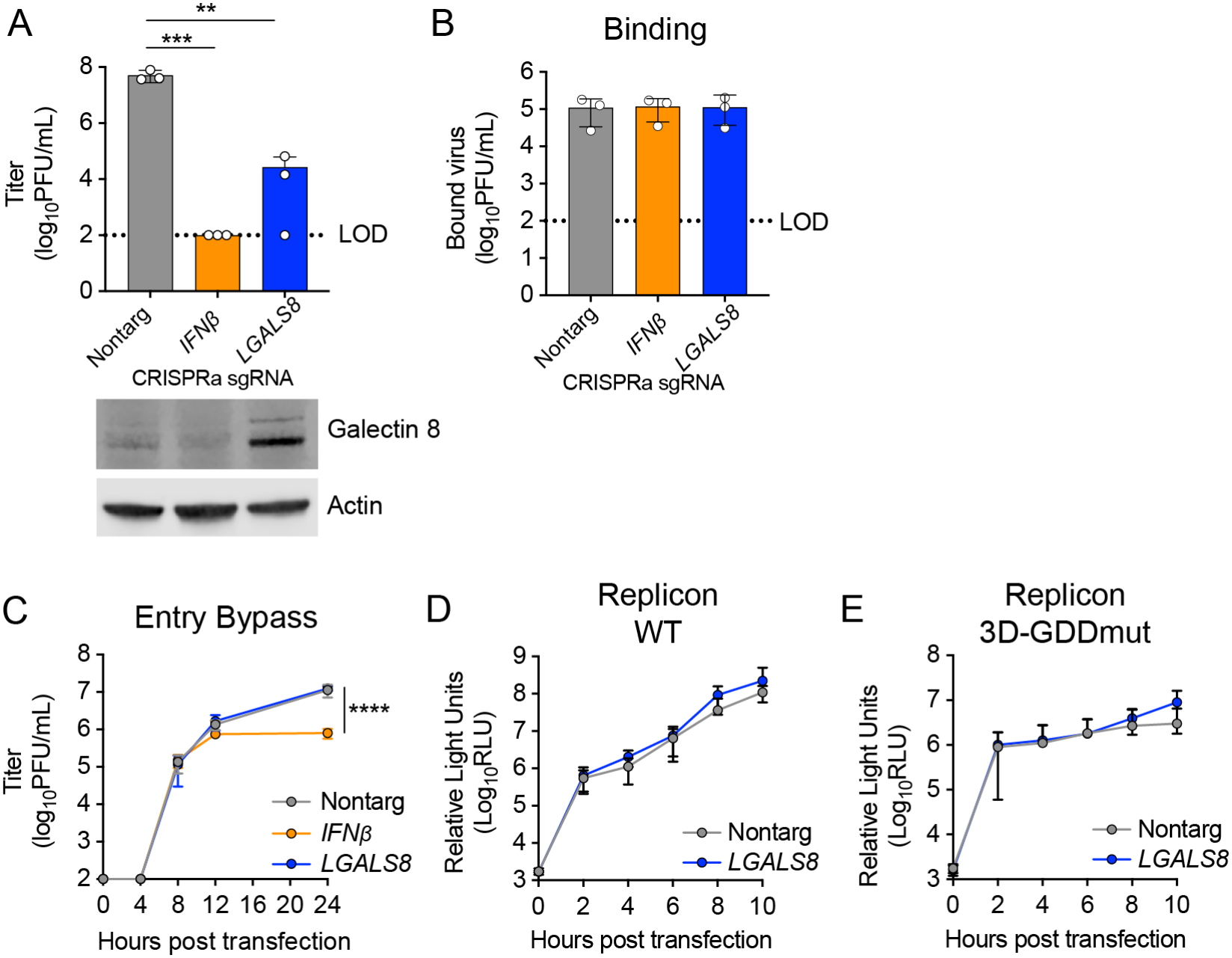
Galectin 8 inhibits enteroviruses at the late post entry step of the viral life cycle. **(A)** A549 Nontargeting (Nontarg), *IFNβ*, or *LGALS8*-CRISPRa cells were infected with CVB3 at an MOI of 0.1 for 48hrs. **(B)** In a cold binding assay, CVB3 at 100 MOI was allowed to bind to A549 Nontargeting (Nontarg), *IFNβ*, or *LGALS8*-CRISPRa cells bound with CVB3 at 100 MOI for one hour at 4C. Cells were washed, and bound virus was quantified by plaque assay. **(C)** A549 Nontargeting (Nontarg), *IFNβ*, or *LGALS8*-CRISPRa cells were transfected with infectious CVB3 RNA. Supernatants taken at specified times were quantified by plaque assay. **(D)** A549 Nontargeting (Nontarg) or *LGALS8*-CRISPRa cells were transfected with CVB3-Renilla Luciferase (RLuc) replicon RNA. Cells were harvested at specified times, and RLuc activity was quantified. **(E)** A549 Nontargeting (Nontarg) or *LGALS8*-CRISPRa cells were transfected with CVB3-Renilla Luciferase (RLuc) replicon RNA with a mutation in the 3D polymerase. Cells were harvested at specified times, and RLuc activity was quantified. Graphs represent the mean with error bars representing standard deviation. Two-way ANOVA with Dunnett’s test comparing each group to the scramble control, n=3 biological replicates (C).

### Both galectin 8 isoforms are required and must sense glycans for antiviral activity

NCBI and UniProt annotate four transcript variants which encode two unique galectin 8 proteins, called galectin 8a and galectin 8b^54,55^. Both galectin 8a and galectin 8b isoforms retain the CRD domains. Galectin 8a has been previously implicated in the defense against bacterial pathogens; however, a detailed examination of the contribution of the two major isoforms to pathogen suppression in a clean LGALS8-depleted background has not been performed. Using blasticidin- and hygromycin-selectable lentiviral vectors, we expressed LGALS8 isoforms 8a and 8b individually or together in *LGALS8*-targeted A549 cells, with single-vector Fluc and dual-vector Fluc/Fluc as controls and then infected the cells with CVB3. When we reconstituted LGALS8a or LGALS8b separately, viral replication was similar to that in control Fluc cells. However, when cells were reconstituted with both isoforms (LGALS8a+b), CVB3 titers were significantly reduced (Figure 3A). Since galectin 8 is a tandem repeat galectin with an N terminal and C terminal CRD domain that both sense glycans, we asked whether both isoforms are needed to sense glycans or if only one isoform was sufficient. We targeted glycan sensing of the N terminal CRD, which senses α2-3-sialylated and 3’-sulfated galactosides, with a R69H mutation in both isoforms^62,63^. When these were reconstituted in *LGALS8*-targeted cells either individually or together, CVB3 replication was restored in all three conditions, indicating that both isoforms need a glycan-sensing N terminal CRD for antiviral activity (Figure 3B; Supp Fig 2A). To confirm these findings, we used a glycan mimetic that specifically inhibits the N terminal CRD of galectin 8^64^. As in the genetic mutant experiment, in the presence of the glycan mimetic, galectin 8a+b lost antiviral activity (Figure 3C). The C terminal CRD of galectin 8 can also sense non-sialylated β-galactosides, including poly-N-acetyllactosamine (poly-LacNAc)^65,66^. Therefore, we also mutated residues that target this function, LGALS8a R233H and LGALS8b R275H. Like the N terminal mutants, when both isoforms or either alone cannot bind glycans via the C terminal CRD, they lose antiviral activity (Figure 3D, Supp Fig 2B). To solidify these findings, we used a glycan mimetic that specifically inhibits the C terminal CRD of galectin 8a+b^67^. In the presence of this mimetic, the antiviral activity of the galectin 8a+b was partially impaired (Figure 3E). Finally, we used immunofluorescence to visualize the number of infected cells in control, LGALS8a+b WT, LGALS8a+b R69H, or LGALS8a R233H/LGALS8b R275H mutants (Supp Fig 2C). In support of the plaque assay data, viral capsid protein (VP1) was nearly undetectable in the LGALS8a+b WT. The Fluc and LGALS8a R233H/LGALS8b R275H mutant had similar numbers of cells that were VP1 positive, about 30% each, whereas the LGALS8a+b R69H mutant had almost 60% of cells that were VP1-positive (Supp Fig 2D).

**Figure 3:**
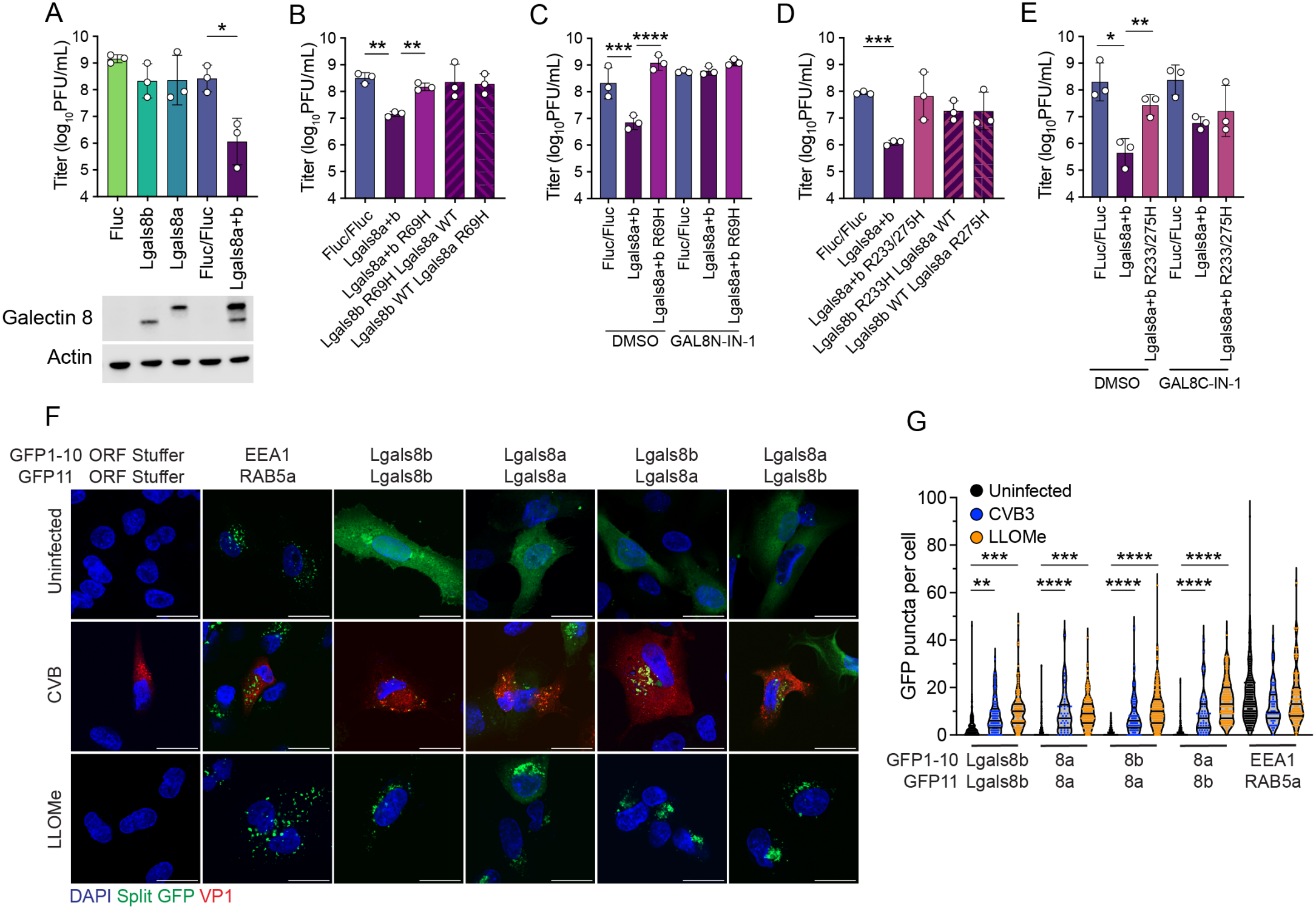
Both protein isoforms of galectin 8 are required and must sense glycans for antiviral activity. **(A)** A549 *LGALS8*-targeted cells were transduced with either Fluc, *LGALS8a, LGALS8b*, or both. Cells were infected with CVB3 MOI of 1 for 48hrs and supernatants were quantified by plaque assay. **(B)** A549 *LGALS8*-targeted cells were transduced with either Fluc, *LGALS8a+b, LGALS8a+b R69H, LGALS8a R69H/LGALS8b* WT, *or LGALS8a* WT*/ LGALS8b R69H*. Cells were infected with CVB3 MOI of 1 for 48hrs and supernatants were quantified by plaque assay. **(C)** A549 *LGALS8*-targeted overexpression cells were treated with DMSO or GAL8N-IN-1 for 3hrs followed by infection with CVB3 MOI 1 for 72hrs. Supernatants were quantified by plaque assay. **(D)** A549 *LGALS8*-targeted cells were transduced with either Fluc, *LGALS8a+b, LGALS8a+b R233/275H, LGALS8a R233H/LGALS8b* WT, *or LGALS8a* WT*/ LGALS8b R275H*. Cells were infected with CVB3 MOI 1 for 48hrs, and supernatants were quantified by plaque assay. **(E)** A549 *LGALS8*-targeted overexpression cells were treated with DMSO or GAL8-IN-1 for 3hrs followed by infection with CVB3 MOI 1 for 72hrs. Supernatants were quantified by plaque assay. **(F)** A549 *LGALS8*-targeted cells were transduced with each split GFP construct for 48hrs followed by infection of CVB3 at 1 MOI for 24hrs. Cells were stained with enterovirus VP1 antibody before imaging. **(G)** Split-GFP experiment was quantified by counting puncta per cell. Puncta counts are shown per cell, with each point representing one cell and bars showing the mean; statistical tests were performed on image means, n = 2 independent experiments with 5 images per condition each. Graphs represent the mean with error bars representing standard deviation. Brown-Forsythe ANOVA with Dunnett’s multiple comparison test, n=3 biological replicates (A, B, D) or One-way ANOVA with Tukey’s multiple comparison test, n=3 biological replicates (C, E).

Previous studies demonstrate that galectin 8 forms homodimers^66^. As isoforms a and b together confer antiviral activity, whereas neither alone does, we hypothesized that they may interact in our experimental system. To test this, we utilized a split GFP system with one isoform tagged with GFP1-10 and the other isoform tagged with GFP11^68^. As a negative control for random GFP complementation, we used beta-galactosidase (herein “ORF Stuffer”) which should not interact with itself. Our positive control for GFP complementation was the C termini of EEA1 and RAB5a, which are known interacting partners at the endosome. We used flow cytometry to quantify the percentage of cells with detectable GFP reconstitution (Supp Fig 2E). Whether we expressed the ORF stuffer control alone or with one of the isoforms, very little GFP was detected. When each galectin 8 isoform was expressed with itself or the other isoform, almost all cells were GFP-positive, suggesting that each isoform is within close proximity to itself or the other isoform.

To examine the spatial distribution of the GFP signal, we used immunofluorescence microscopy in the absence or presence of CVB3 infection (Figure 3F). To track infected cells, we stained cells with an antibody targeting VP1. In uninfected cells, GFP was reconstituted in a diffuse pattern around the cytoplasm when galectin 8 a+a, b+b, a+b, or b+a was expressed. By contrast, during CVB3 infection, the GFP signal was more punctate (Figure 3F & 3G). Quantifications showed that infected cells had higher numbers of puncta per cell compared to uninfected controls, which exhibited a dim and diffuse signal (Figure 3G). We did not observe the overlap of galectin 8-GFP with VP1 signals that might be predicted for an entry-based antiviral mechanism (Figure 2). However, the data was collected at a late infection time point to ensure sufficient accumulation of VP1. That VP1 pool may reflect replication factories or newly assembled virions, rather than incoming capsids. To determine whether the various isoform pairs localized to damaged endosomes, we treated cells with the lysomotropic agent L-Leucyl-L-Leucine methyl ester (LLOMe). In the presence of LLOMe, when each isoform was expressed with itself or the other isoform, strong GFP puncta formed and resembled EEA1+Rab5a endosomal puncta (Figure 3F). These data suggest that galectin 8 isoforms a and b are likely capable of forming homodimers or heterodimers that re-localize to LLOMe-damaged endosomes and become more punctate upon CVB3 infection. However, the functional anti-CVB3 effects of galectin 8 may be specific to the galectin 8 a+b heterodimer.

### Galectin 8-mediated antiviral activity is NDP52- and ATG7-independent

Previous studies have implicated NDP52, a selective autophagy factor, and ATG7, a canonical macroautophagy effector enzyme, as key components of galectin 8-mediated inhibition of various pathogens^42,48^. As neither was a strong hit in the CRISPR screen (Supp Fig 3A), we asked whether galectin 8-mediated inhibition of CVB3 required NDP52 or ATG7. We used CRISPR-Cas9 to silence ATG7 in *LGALS8*-CRISPRa A549 cells or in Nontargeting CRISPRa control cells. Notably, when ATG7 was depleted in *LGALS8*-CRISPRa A549 cells, galectin 8 still inhibited CVB3 replication, with no loss of antiviral activity (Figure 4A). However, loss of ATG7 resulted in disrupted autophagy signaling, as measured by LC3 flux during chloroquine treatment (Figure 4B).

**Figure 4:**
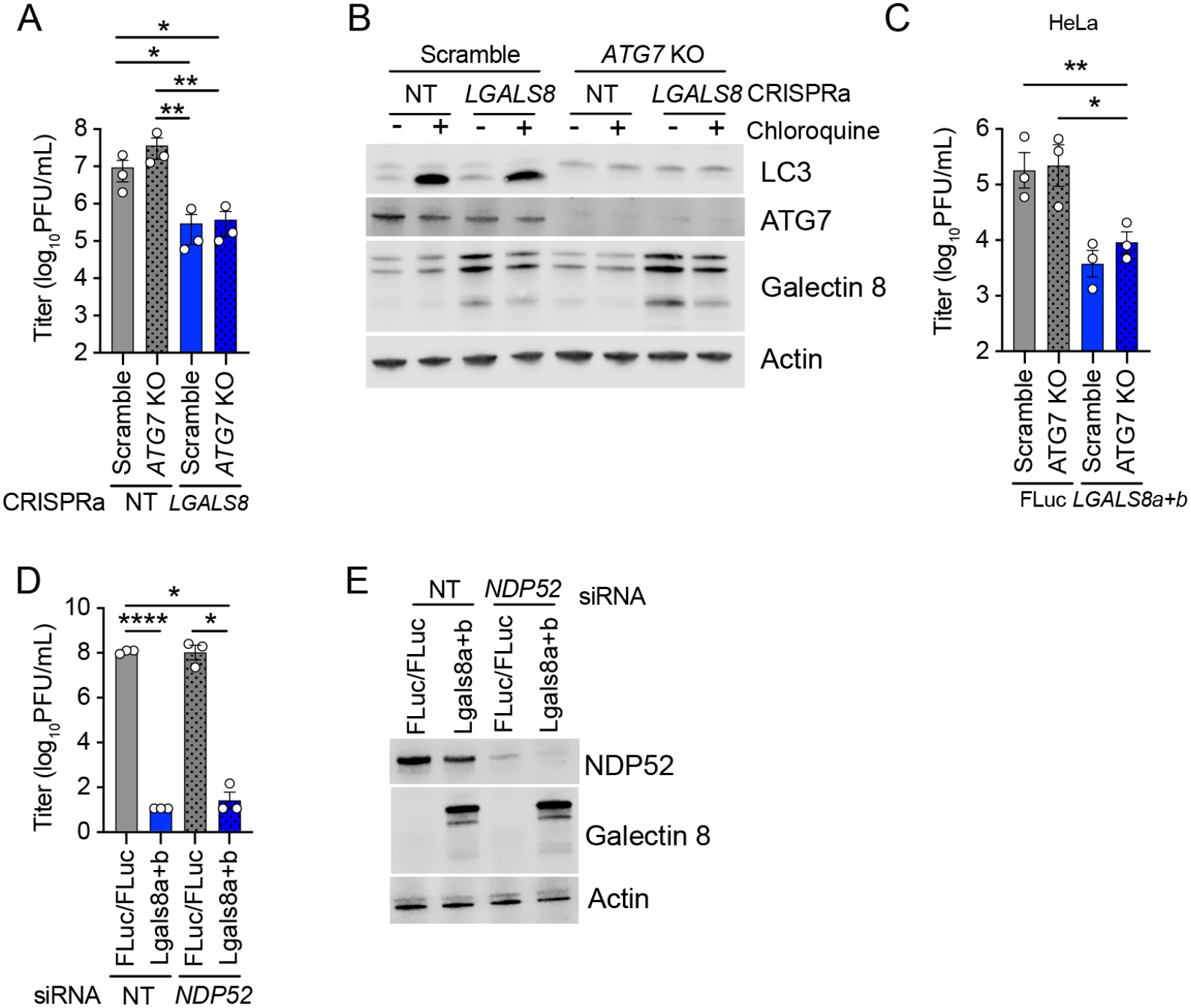
Galectin 8 mediated antiviral activity is NDP52 and ATG7-autophagy independent. **(A)** A549 Nontargeting (NT) or *LGALS8*-CRISPRa cells were depleted of ATG7 using CRISPR/Cas9. These cells were infected with CVB3 MOI 5 for 24hrs. Supernatants were quantified by plaque assay. **(B)** A549 Nontargeting (NT) or *LGALS8*-CRISPRa cells targeted with control or ATG7 sgRNAs using CRISPR/cas9 were treated with 50uM of chloroquine for 8hrs and harvested for western blot. **(C)** HeLa scramble or ATG7 KO cells were reconstituted with FLuc control or LGALS8a+b followed by infection of CVB3 at an MOI of 1 for 8hrs. Supernatant was quantified by plaque assay. **(D)** A549 Fluc or LGALS8a+b cells were treated with NDP52-targeting or control siRNA followed by infection with CVB3 at MOI 1 for 48hrs. Supernatant was quantified by plaque assay. **(E)** Fluc or LGALS8a+b cells were treated with NDP52-targeting or control siRNA followed by treatment with 50uM of chloroquine for 8hrs. Graphs represent the mean with error bars representing standard deviation. One-way ANOVA with Tukey’s multiple comparison test, n=3 biological replicates (A, C, D).

As an additional verification, we used previously established HeLa ATG7 KO cells^69^. Comparable to A549s, when ATG7 was depleted in HeLa cells, galectin 8a+b were still suppressive (Figure 4C). Since NDP52 is the autophagy receptor that bridges damaged endosomes sensed by galectin 8 to the autophagy machinery^48,70^, we used siRNA to deplete NDP52 in LGALS8a+b A549 cells or in Fluc/Fluc control cells. Depletion of NDP52 by siRNA had no impact on galectin 8-mediated suppression of CVB3 replication (Figure 4D). Using western blot, we confirmed efficient knockdown of NDP52 by siRNA as well as overexpression of galectin 8 (Figure 4E). Additionally, we found through RNAseq that *Ndp52* is not expressed in the *IRF3/5/7* KO MEFs, the original cells in which we performed the screen (Supp Fig 3B). These data show that the mechanism by which galectin 8 inhibits CVB3 is independent of both autophagy factors NDP52 and ATG7, suggesting an alternative cellular pathway in galectin 8-mediated suppression of CVB3.

### Galectin 8 knockout mice are more susceptible to CVB3 disease

The role of galectin 8 in controlling pathogens in vivo has not been addressed. To examine galectin 8 in viral pathogenesis, we infected *Lgals8*^+/+^ and *Lgals8*^-/-^ mice with CVB3 by the oral inoculation route^71^. 7-day old *Lgals8*^+/+^ and *Lgals8*^-/-^ pups were infected and tissues were collected at 48 h to quantify viral burden. While viral titers were similar in the small intestine (Figure 5A), *Lgals8*^-/-^ pups had higher levels of viral titers in the colon (Figure 5B). Additionally, the blood of *Lgals8*^-/-^ pups had increased viral titers (Figure 5C), as did secondary sites of infection such as liver (Figure 5D) and brain (Figure 5E). Other tissues commonly targeted by CVB3, such as the pancreas and heart, had slightly increased viral titers but did not reach significance (Supp Fig 4A & B). To further understand the role of galectin 8 in intestinal epithelial infection, we made intestinal derived organoids from *Lgals8*^+/+^ and *Lgals8*^-/-^ mice. *Lgals8*^-/-^ organoids had increased viral replication compared to *Lgals8*^+/+^ organoids (Figure 5F). Additionally, by immunofluorescence, *Lgals8*^-/-^ organoids had a greater number of cells expressing double-stranded RNA (vRNA) (Figure 5G). Together, these data show that galectin 8 is an important anti-CVB3 factor within the intestinal epithelium.

**Figure 5:**
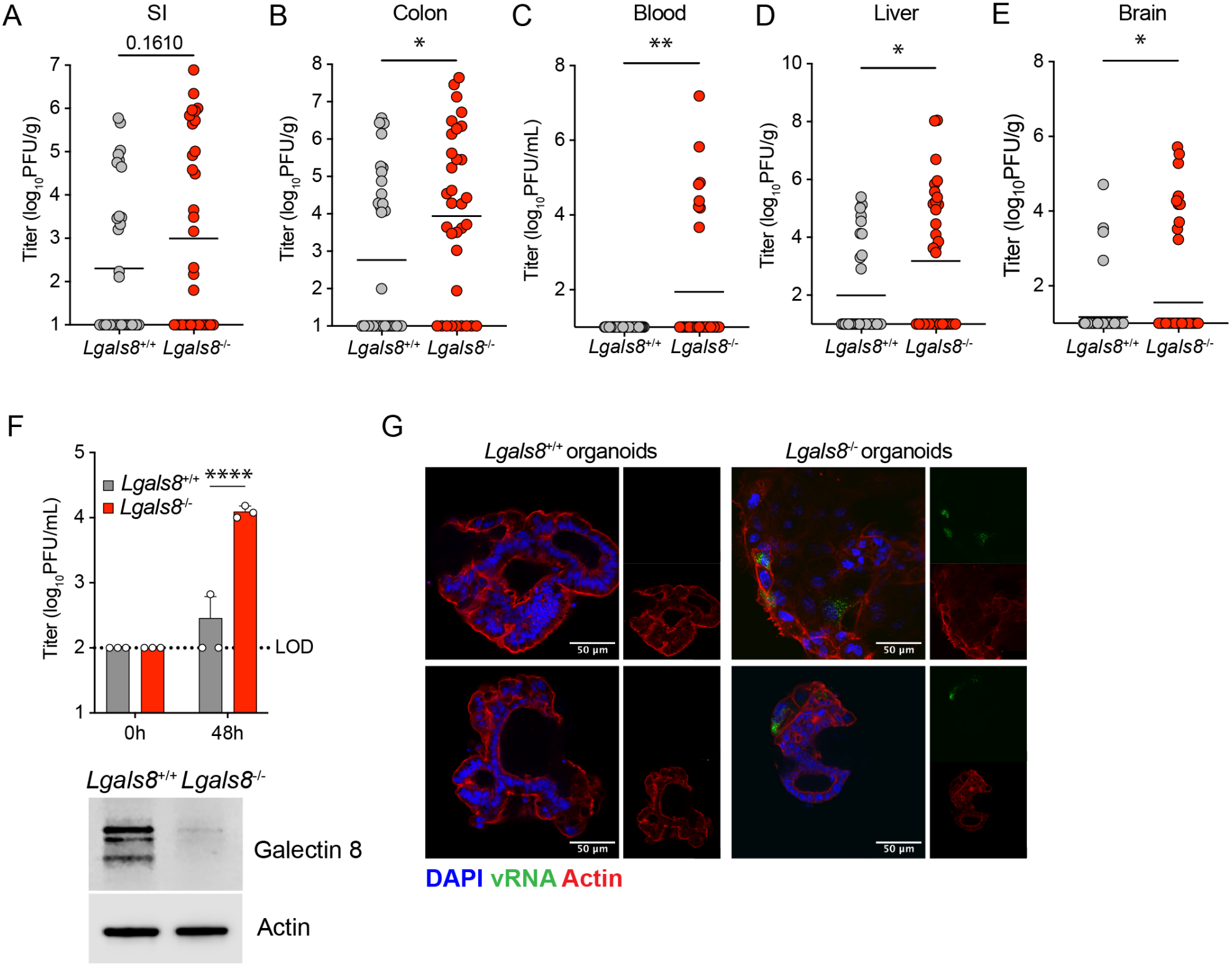
Galectin 8 knockout mice are more susceptible to CVB3 disease. 7-day old *Lgals8*^+/+^ and *Lgals8*^-/-^ pups were infected by the oral route with 1e6 PFU of CVB3 and tissues were harvested at 48hrs post inoculation small intestine (A), colon (B), blood (C), liver (D), brain (E). **(F)** Intestinal organoids from *Lgals8*^+/+^ and *Lgals8*^-/-^ mice were infected with 5e6 PFU per 24 well of Neutral Red CVB3. Organoids were exposed to light at 6hrs post inoculation and supernatants were harvested and titered by plaque assay. **(G)** Organoids were plated on chamber slides and infected with 1e6 PFU per chamber for 48hrs followed by staining for dsRNA (green) and Actin (red). A-E was performed four times from *Lgals8*^+/-^ breeding for a total of 33 pups/genotype. Statistics were performed with a Mann-Whitney test **(A-E)** or a 2 way ANOVA, n=3 biological replicates (F).

## Discussion

Galectin 8 has been previously identified as a cell intrinsic anti-pathogen effector against different families of viruses and bacteria^42,47,51,61^. The main mechanism previously reported involves galectin 8-driven recruitment of NDP52, followed by ATG7-mediated autophagic degradation of damaged, pathogen-containing membranous compartments. A separate mechanism was described showing that a nonenveloped virus, Adenovirus, can be directly targeted by galectin 8 if the capsid protein VI is mutated to evade autophagic machinery^45^. This suggests that galectin 8 may have multiple mechanisms to protect against a wide range of pathogens.

We found that both human and mouse galectin 8 inhibit enterovirus entry, consistent with other studies. Expression of both protein isoforms on a galectin 8 knockout background inhibited CVB3, whereas either isoform alone was not sufficient for antiviral activity. Previous studies showing anti-pathogen effects of galectin 8 have typically expressed one isoform in cells that were not genetically silenced for endogenous galectin 8 expression. The cellular models in those systems may have had sufficient endogenous expression of the other isoform, or the anti-pathogenic mechanisms did not require both isoforms. If the latter, then our data would suggest that galectin 8 inhibits enteroviruses by a unique two-isoform mechanism. Similar to previous studies, we also confirmed the requirement of glycan sensing of galectin 8. The inhibition of galectin 8 requires both N terminal and C terminal carbohydrate sensing on both isoforms, suggesting they inhibit in a glycan dependent manner. However, our data suggest that the downstream clearance mechanism by which galectin 8 reduces CVB3 infection differs from previously published literature. Indeed, to our surprise, we did not observe a requirement for either NDP52 or ATG7 in galectin 8-mediated suppression of CVB3, suggesting a clearance mechanism that is independent of canonical autophagy. However, it is important to note that in our data, ATG7 depletion in the absence of CRISPRa-driven galectin 8 expression modestly increase CVB3 infection, consistent with a prior study^61^. This suggests a basal level of viral clearance by autophagy in unperturbed cells, whereas induction of galectin 8 drives viral suppression independently of NDP52- and ATG7-mediated autophagy.

Although galectins have been mostly recognized as regulators of host pathogen interactions, their roles during enterovirus infection remain incompletely understood. Intriguingly, different members of the galectin family have been shown to exert opposing effects on enteroviruses. Galectin 1 has been shown to promote enterovirus A71 infection through binding to VP1 and VP3, thus enhancing virion stability^72^. Galectin 3 has been shown to be a proviral factor for enterovirus A71, but the mechanism was not well defined^73^. Like galectin 8, galectin 9 has been identified as a suppressor of many enterovirus infections. One study showed that galectin 9 directly targets VP2 of enterovirus A71, enterovirus D68, and CVB2 but not poliovirus^74^. The authors mapped a specific domain within the linker region that connects the two CRD domains as a VP2-galectin 9 interaction site. While galectin 9 has multiple splice variants, like galectin 8, they do not appear to work together to inhibit infection. Each isoform alone could inhibit these enteroviruses as long as the isoform maintained the specific residues within the linker region that interacts with the capsid proteins. These findings suggest that galectin 9-mediated restriction of enteroviruses can involve protein interactions outside the canonical carbohydrate recognition domains. Instead, our findings indicate a requirement of the functional CRD domains within both isoforms of galectin 8. Thus, that galectin family members may restrict enteroviruses through different molecular mechanisms.

Our study also defines an *in vivo* role for galectin 8 in CVB3 pathogenesis, which has previously been modeled by ablating IFN responses. To do this, we generated galectin 8-deficient mice and used an oral infection model in neonatal pups to examine how loss of galectin 8 impacts enterovirus infection and dissemination. We found that the colon had significantly higher levels of detectable viral infection compared to control animals. However, what was most striking was the difference in dissemination between *Lgals8*^+/+^ and *Lgals8*^-/-^ mice. Several studies have shown that ablation of type I IFN signaling allows animals to become permissive to oral inoculation^9,29^. This suggests that galectin 8 may play an important role in limiting the spread of CVB3 from the initial site of infection. Using small intestinal organoids, we showed that the intestinal epithelium of *Lgals8*^-/-^ mice was more susceptible to CVB3. Interestingly, many of the bacterial pathogens that have been identified to be susceptible to galectin 8-mediated suppression are also enteric pathogens, such as *Salmonella, Listeria*, and *Shigella*^42^. These observations raise the possibility that galectin 8 plays an important role in interferon-mediated intestinal defense against pathogens that encounter or invade the intestinal epithelium. Future studies examining the susceptibility of *Lgals8*-deficient mice to other enteric pathogens will be important for determining whether galectin 8 has a broader role in preventing systemic spread of infections originating in the gastrointestinal tract.

## Acknowledgements

We thank Robert C. Orchard for CRISPR activation plasmids (dCas9-VP64 and pXPR_502) and helpful comments. We thank Josephine Thinwa for the HeLa parental and ATG7 KO cell lines and Aakriti Jain for helpful suggestions. This work was funded by NIH grants AI158124 and AI169451 (J.W.S.). A.I.W. was supported by HHMI Hanna H. Gray (GT16783). E.R.P was supported by NIH T32 grant AI007520. Imaging was performed on a microscope that was supported by NIH 1S10OD034383 to Dr. Neal Alto.

## Author contributions

Conceptualization: AIW and JWS; Investigation: AIW, ERP, MCC, JM, KH, and CCM; Validation and Data Curation: AIW; Software: AIW, ZY, and CX; Formal Analysis, Visualization, Writing – Original Draft: AIW, and JWS. Writing – Reviewing and Editing: AIW, ERP, MCCVD, JM, KH, CCM, ZY, CX, and JWS; Project coordination, Funding acquisition: JWS.

## Data availability

The sequencing data generated in this study will be made available through NCBI GEO upon manuscript acceptance.

## Materials and Methods

### Cells

*Irf3/5/7* knockout mouse embryonic fibroblasts (*Irf3/5/7* KO MEF) (M. Diamond, Washington University St. Louis)^52^, HeLa H1 (J. Pfeiffer, UTSW), HeLa parental and ATG7 KO (J. Thinwa and H. Virgin, A549, HeLa, and 293T cells (C. Rice, The Rockefeller University) and all derivatives were maintained in DMEM (Gibco) supplemented with 10% FBS (Gibco) and 1x non-essential amino acids (NEAA; Gibco). All derived stable cells expressing selectable markers were grown in complete DMEM containing puromycin (Gibco; *Irf3/5/7* KO MEF: 4µg/mL, A549: 4µg/mL), blasticidin (Gibco; *Irf3/5/7* KO MEF: 20µg/mL, A549: 20µg/mL, HeLa: 20µg/mL), G418/Geneticin (Gibco; A549: 1 mg/mL), and/or hygromycin (Invitrogen; *Irf3/5/7* KO MEF: 100µg/mL, A549: 500µg/mL, HeLa: 400µg/mL). All cells were incubated at 37°C in 5% CO_2_. All cell lines have been STR profiled and confirmed negative for mycoplasma contamination by PCR testing (Venor GeM mycoplasma detection kit, Sigma).

### Viruses

CVB3 was provided by J. Pfeiffer; Echovirus 11 (E11) (Gregory strain) and EV71 (1095 strain) were provided by C. Coyne (Duke University); EVD68 (US/MO14 strain) was provided by R. Orchard (UTSW). CVB3, E11, and EV71 were propagated in HeLa cells and quantified by plaque assay in HeLa cells. EVD68 was propagated in HeLa H1 cells and quantified by plaque assay in RD cells. All enteroviruses were subsequently purified by ultracentrifugation over a 30% sucrose cushion, as described previously^75^. Organoid experiments were performed with light-sensitive neutral red (NR)-incorporated viral particles. CVB3 was propagated in the presence of NR (10µg/mL) under semi-dark conditions and purified under semi dark conditions by ultracentrifugation over a sucrose cushion^76^. The following viruses were propagated as previously described: YFV-Venus and VEEV-GFP^5^, CVB3-GFP, PIV3-GFP, SINV, and VSV^77^. Ad5V-GFP was provided by R. Gerard.

### Biosafety

All viral infections were performed in a Biosafety Level 2 (BSL2) facility equipped with the appropriate safety features to prevent biohazardous exposure or unintentional pathogen release. Experiments and biosafety protocols were reviewed and approved by the Institutional Biosafety Committee, according to guidelines provided by the UT Southwestern Office of Business and Safety Continuity.

### Mice

Animal studies were carried out in specific-pathogen-free barrier facilities managed and maintained by the UTSW Animal Resource Center. Infections were performed in animal biosafety level 2 containment. Facilities were maintained at an acceptable range of 68–79 °F at a humidity of 30–70% on a 12 h dark/12 h light cycle. All procedures used in this study complied with federal and institutional guidelines enforced by the UTSW Institutional Animal Care and Use Committee (IACUC) and the UTSW Institutional Biosafety Committee and were granted institutional approval after veterinary and committee review (protocol #2016-101828).

The mouse strain used for this research project, C57BL/6N-Lgals8tm1(KOMP)Vlcg/Mmucd, RRID:MMRRC_048410-UCD^71^, was obtained from the Mutant Mouse Resource and Research Center (MMRRC) at University of California at Davis, an NIH-funded strain repository, and was donated to the MMRRC by The KOMP Repository, University of California, Davis; Originating from David Valenzuela, Regeneron Pharmaceuticals, Inc^71^. Recovered mice were backcrossed 4 generations to C57BL/6J mice (#000664, The Jackson Laboratory). Genotyping was outsourced to Transnetyx. All infected mice were monitored daily for weight, clinical appearance and mortality.

### Genome-wide CRISPR screen

The mouse Brie CRISPR knockout pooled library and lentiviruses (catalog no. 73633, 73633-LV; Addgene) along with LentiCas9-Blast (catalog no. 52962; Addgene) were obtained from Addgene^78,79^. Mouse Brie CRISPR knockout in lentiGuide-Puro pooled library was a gift from David Root and John Doench (Addgene #73633). LentiCas9-Blast was a gift from Feng Zhang (Addgene plasmid # 52962). The screening protocol was modified for *Irf3/5/7* KO MEF and CVB3 infection from methods previously described^80,81^. Briefly, the library was transduced with lentivirus at an MOI of 0.5 for 48hrs at a 400x coverage. Cells were selected in 4µg/mL of puromycin for 2 days and then frozen. To perform the screen, library cells were thawed and plated 2 days later. Cells were then treated with 1000U/mL of IFNβ for 24hrs prior to infection. Cells were infected with CVB-GFP for 12hrs, harvested, pooled, centrifuged, and resuspended in PBS containing 2% FBS and 0.5mM EDTA for FACS. FACS was performed using a FACSAria II (Becton Dickenson) flow cytometer kept at 4°C to collect all GFP-positive cells (in PBS, 50% FBS, 50 mM HEPES). Sorted cells were then lysed, and genomic DNA was extracted. PCR was then performed to amplify and barcode sgRNA sequences for next-generation sequencing (NGS). One hundred microliter PCR reactions containing 6 µg gDNA, Ex Taq polymerase, pooled P5 and barcoded P7 primers were performed for each condition and pooled. PCR product was purified for NGS using AMPure XP beads. Samples were then sequenced using Illumina NextSeq 500, and raw sequencing results were processed and mapped to the Brie CRISPR Knockout Library. MAGeCK software was used for determining enriched sgRNAs in screening samples.

### RNA-sequencing to determine IFN-induced transcripts in IRF3/5/7 KO MEF

*Irf3/5/7* KO MEF were treated with 1000U/mL of mouse IFNβ for 6hrs. Cells were removed from plate with accumax (catalog no, AM-105; Innovative Cell Technologies) and centrifuged at 400g for 5 minutes. Supernatant was removed and cells were resuspended in 50µl of DNA/RNA shield (R1100S; Zymo Research;). Samples were sequenced at Plasmidaurus. Quality of the fastq files was assessed using FastQC v0.12.1. Reads were then quality filtered using fastp v0.24.0 with poly-X tail trimming, 3’ quality-based tail trimming, a minimum Phred quality score of 15, and a minimum length requirement of 50 bp. Quality-filtered reads were aligned to the reference genome using STAR aligner v2.7.11 with non-canonical splice junction removal and output of unmapped reads, followed by coordinate sorting using samtools v1.22.1. PCR and optical duplicates were removed using UMI-based deduplication with UMIcollapse v1.1.0. Alignment quality metrics, strand specificity, and read distribution across genomic features were assessed using RSeQC v5.0.4 and Qualimap v2.3, with results aggregated into a comprehensive quality control report using MultiQC v1.32. Gene-level expression quantification was performed using featureCounts (subread package v2.1.1) with strand-specific counting, multi-mapping read fractional assignment, exons and three prime UTR as the feature identifiers, with counts grouped by gene_id. Final gene counts were annotated with gene biotype and other metadata extracted from the reference GTF file. Sample-sample correlations for sample-sample heatmap and PCA were calculated on normalized counts (TMM, trimmed mean of M-values) using Pearson correlation. Differential expression was done with edgeR v4.0.16 using standard practice including filtering for low-expressed genes with edgeR:filterByExprwith default values.

### LentiCRISPRv2 and CRISPR activation Cloning and plasmids

CRISPR sgRNA guides were cloned in the pLentiCRISPRv2 or pXPR_502 plasmid backbone as previously described^79,82^ or purchased from Vectorbuilder. All sgRNA sequences used for generating CRISPR sgRNAs are in Table 1. All LentiCRISPRv2 plasmids (expressing a selectable marker of resistance to puromycin, blasticidin, neomycin, or hygromycin) were purchased from Addgene and amplified according to instructions. LentiCRISPRv2 (puro) was a gift from Feng Zhang (Addgene plasmid # 52961). LentiCRISPRv2 blast was a gift from Brett Stringer (Addgene plasmid # 98293). Vectorbuilder CRISPR plasmids were based on a dual guide approach with both guides expressed from separate U6 promotors. pXPR_502 was a gift from John Doench & David Root (Addgene plasmid # 96923). lenti dCAS-VP64_Blast was a gift from Feng Zhang (Addgene plasmid # 61425).

**Table 1:**
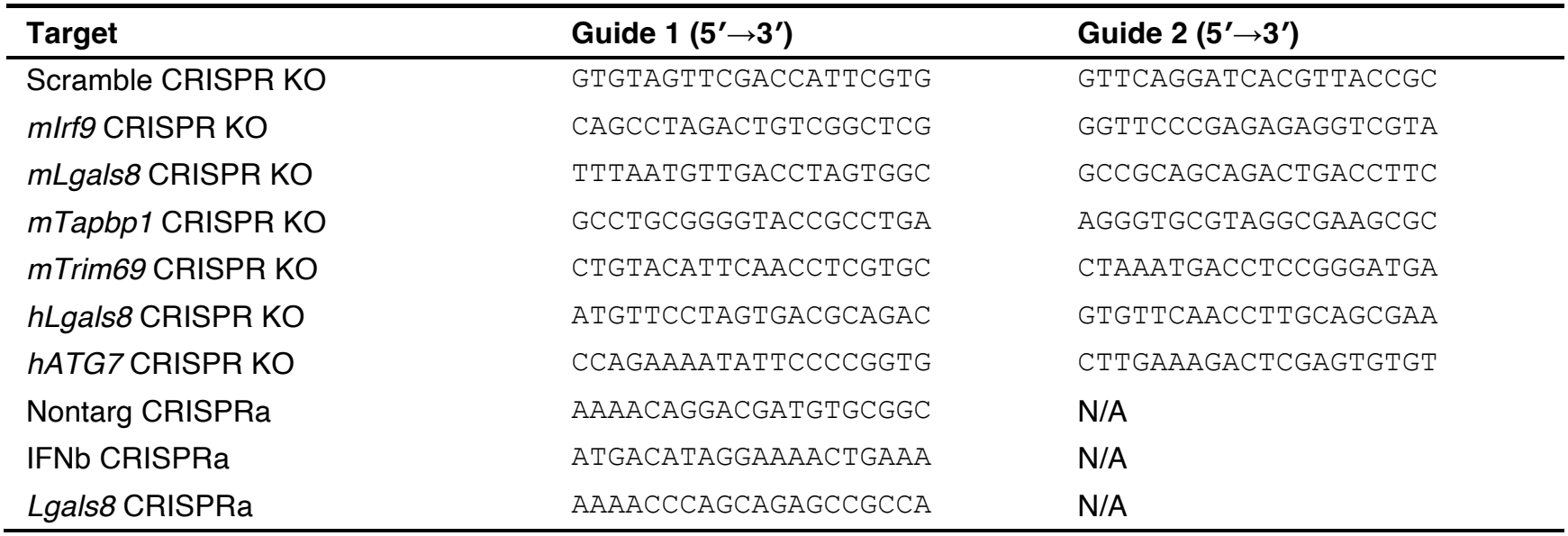
sgRNA sequences used in this study.

### Overexpression cloning and plasmids

Human CAR expression plasmid was purchased from GeneCopoeia (GC-M0628) and gateway cloned into a SCRHYG lentivirus expression vector under hygromycin resistance^77^. All galectin 8 overexpression plasmids and controls were synthesized by g block with ATTB arms on each side. G blocks were BP cloned (BP Clonase II, catalog no. 11789020; Invitrogen) into pDONR-221 and then LR cloned (LR Clonase II, catalog no. 11791020; Invitrogen) into SCRBBL or SCRHYG lentivirus backbones. All plasmids were midi prepped and sequence confirmed.

### Lentivirus production and transduction

To generate lentivirus pseudoparticles, 350,000 293Ts were plated onto poly-lysine-coated 6-well plates. Lentiviral packaging plasmids expressing VSV-g and Gag-pol were then mixed with SCRPSY plasmids at a ratio of 0.1 µg:0.5 µg:2.5 µg, respectively, or LentiCRISPRv2 plasmids at a ratio of 0.2 µg:0.8 µg:1 µg, respectively. Plasmids were incubated for 20 min with a mix of XtremeGENE9 transfection reagent (Roche) and OptiMEM (Gibco). Transfection complexes were then added to 293T cells in 1 mL of DMEM supplemented with 3% FBS dropwise. After 6 hours of incubation, media was changed to 1.5 mL of DMEM supplemented with 3% FBS. Supernatants containing lentiviral pseudoparticles were harvested at 48 and 72 hr post-transfection. Lentiviral pseudoparticles were then processed by adding 4 µg/mL (A549 and HeLa) or 16ug/mL (*Irf3/5/7* KO MEF) Polybrene (Sigma) and 20 mM HEPES, centrifuging at 1500 rpm for 5 min to remove cell debris. They were then stored at -80°C until transductions.

Lentivirus transductions were performed in 6-well plates after plating 100,000 cells (*Irf3/5/7* KO MEF) or 200,000 (A549). Final volume of transductions was either 1 mL or 1.5 mL of lentivirus mixed with ‘pseudoparticle’ DMEM (DMEM supplemented with 3% FBS, 4 µg/mL Polybrene, and 20 mM HEPES). After a 6hr incubation at 37°C, 2 mL of complete DMEM was added to all transductions. Transduced cells were split into selection media 48hr post-transduction and passaged for a minimum of three passages in selection media.

### siRNA knockdown

A549s were plated in 96 well plates at 10,000cells/well the day before transfection. Cells were transfected with DharmaFECT1 (cat no. T-2001-02; Dharmacon) according to the manufacture’s protocol. Cells were transfected with SMARTpool siRNAs that contained 4 siRNA as follows: Nontargeting (cat no. D2-001810-10-05; Dharmacon) and human CALCOCO2 (NDP52) (cat no. L2-010637-01-0005; Dharmacon). Following transfection, cells were incubated for 48hrs before infection at indicated MOI and time.

### Cell culture viral infections

Cells were plated in a 24-well plate the day before infection: *Irf3/5/7* KO MEF 10,000 cells/well, A549 50,000 cells/well, HeLa 80,000 cells/well. Cells were infected at the indicated MOI at room temperature with rocking for 1hr. After adsorption, cells were washed three times with PBS prewarmed complete DMEM was added, and infection was allowed to proceed for the indicated amount of time. For reporter viruses, cells were removed with Accumax (catalog no, AM-105; Innovative Cell Technologies) and fixed in 1% paraformaldehyde for 30 minutes. Cells were centrifuged at 1,500g for 5 minutes. Supernatant was removed from cell pellets and fixed cells were resuspended in FACS buffer (PBS with 3% FBS). Flow cytometry was performed on the Stratedigm S100EON benchtop flow cytometer, with analysis in FlowJo. For titering experiments, supernatants were collected at indicated time points and frozen at -80°C until titration by plaque assay.

### IFN treatments

IFN treatments were performed using recombinant human IFN Beta 1a (PBL Assay Science) and recombinant mouse IFN beta (PBL Assay Science). Respectively, IFN was diluted to the indicated concentration in complete DMEM to a total volume of 1 ml (12 well plate for RNAseq) or 10mL (15cm plate for screen) and incubated with cells for 24hr prior to infection.

### Plaque assays

CVB3 plaque assays were performed in HeLa cells overlaid with a 1:1 mixture of 1% agarose and 2x DMEM (10% FBS, 2% pen/strep, 2% NEAA). Plaques were enumerated at 40hpi by fixing in 3.7% formaldehyde followed by staining with crystal violet.

### CVB3 Binding assay

Cells were seeded in 24-well plates at 50,000 cells per well the day before infection. CVB3 was added at 100 MOI and allowed to adsorb to cells for 1hr at 4°C with horizontal rocking. After adsorption, cells were washed five times with cold PBS. After final wash, 200µl of DMEM was added to the wells and the plates were frozen at -80°C. After three freeze-thaw cycles, bound virus was titrated by plaque assay.

### *in vitro* transcription of viral infectious RNA and replicon RNA

The T7 RiboMAX Express Large-Scale RNA Production System (catalog no. P1320; Promega) was used to *in vitro* transcribe CVB3 viral RNA and replicon RNA. Resulting RNA was purified from the reaction using the MEGAclear Transcription Clean-Up Kit (catalog no. AM1908; ThermoFisher) and quantified by Nanodrop.

### Transfection of viral infectious RNA (entry bypass) and replicon RNA

For CVB3 entry bypass assays, 50,000 cells per well were plated in a 24-well plate the day before transfection. The TransIT-mRNA Transfection kit (catalog no. MIR2250; Mirus Bio) was used to transfect 100ng infectious RNA, according to manufacturer’s instructions. For CVB3 replicon assays, 100ng of viral replicon RNA was transfected into cells. The transfected cells were harvested using Renilla lysis buffer at the indicated time points. Renilla luciferase activity was measured using the Renilla Luciferase Assay system (catalog no. E2820; Promega) and LUMIstar OPTIMA Microplate Reader (BMG LABTECH).

### Western blotting

Cells were lysed with M-PER (Mammalian Protein Extraction Reagent, Thermo Scientific) containing 1x complete protease inhibitor cocktail (Roche) at 4°C for 5 min. For running SDS–PAGE, lysate was thawed on ice and mixed to a final concentration of 1x SDS Loading Buffer (0.2 M Tris-Cl pH 6.8, 5% SDS, 25% Glycerol, 0.025% Bromophenol Blue, and 6.25% beta-mercaptoethanol). Samples were run on 4-20% precast mini-protein TGX gels (catalog no. 4561093 or 4561096; Bio-Rad) and transferred to nitrocellulose membranes using a TransBlot Turbo system (Bio-Rad). Membranes were washed in Tris Buffered Saline, with Tween-20 (TBS-T [20 mM Tris, 150 mM NaCl, 0.1% Tween-20]) followed by incubation of primary antibody in blotting accelerator (catalog no. PR20039; Proteintech) for 30 minutes at room temperature. Primary antibodies are as follows: IRF9 (1:1,000, catalog no. 14167-1-AP; Proteintech), STAT1 (1:1,000, catalog no. 66545-1-Ig; Proteintech), ACTIN (1:5000, catalog no. 81115-1-RR; Proteintech), GAPDH (1:5,000, catalog no. 60004-1-Ig; Proteintech), GALECTIN 8 (1:1,000, human, catalog no. 45586S; Cell Signaling), Galectin 8 (1:1,000, mouse, catalog no. ab316271; Abcam), LC3 (1:1,000, catalog no. NB100-2220; NovusBio), ATG7 (1:1000, catalog no. 8558; Cell Signaling), NDP52 (1:1,000, catalog no. PA5-30367; Invitrogen). Membranes were washed three times with TBS-T for 3 minutes each. Secondary antibodies (Goat anti-Rabbit 800CW and Goat anti-Mouse 680RD [LI-COR] at 1:5,000 dilutions) diluted in blotting accelerator were incubated with membranes for 15 min. Membranes were then washed three times with TBS-T by rocking for 5 min. Proteins were visualized using the LI-COR Odyssey FC imaging system.

### Glycan mimetics

A549 cells were plated 50,000 cells per well the day before the experiment. Cells were treated with 50µM of GAL8N-IN-1 (catalog no. HY-150235; MedChemExpress) or 75µM of Galectin-8-IN-1 (GAL8C-IN-1; catalog no. HY-155191; MedChemExpress) for 3hrs before infection. Infections were initiated in the presence of the inhibitors for 1hr at room temperature followed by three washes with PBS. Post wash, complete media with inhibitors was added back to cells and supernatants were collected at 48hrs post infection.

### Split GFP cloning and experiments

Genes were synthesized by g block with either GFP1-10 or GFP11 at the N terminal of the protein. The C terminal portion of EEA1 was synthesized as amino acids 1277-1412, which is the domain that has been shown to interact with RAB5a. Gene products were cloned by gateway cloning into pDONR-221 by BP clonase followed by shuttling into lentivirus destination vectors with LR clonase. All products with GFP1-10 were shuttled into SCRBBL for selection by blasticidin and GFP11 products were shuttled into SCRHYG for selection by hygromycin. Lentiviruses were made as described above and stored at -80°C until use. A549 *LGALS8* KO cells were plated the day before transduction at 50,000 cells per well of either a 24 well plate or 8 well chamber slide. The following day, cells were transduced with respective lentiviruses, as described above, and incubated for 48hrs. 48hrs post transduction, 24 well plates were harvested for flow cytometry using 150µl of Accumax (catalog no. AM105; Innovative Cell Technologies) and fixed in 4% paraformaldehyde (PFA). Cells were fixed for at least 30 minutes and then centrifuged at 1,500xg for 5 minutes. Supernatant was removed and fixed cells were resuspended in FACS buffer (PBS with 3% FBS). Flow cytometry was performed on the Stratedigm S1000EON benchtop flow cytometer. Chamber slides were infected with CVB3 at an MOI of 1 for 24hrs and then fixed with 4% PFA and stained (see below).

### LLOMe treatment

0.5 mM of L-Leucyl-L-Leucine methyl ester (hydrochloride) (catalog no. 16008; Cayman Chemical) was reconstituted in DMSO and diluted in complete DMEM. Cells were treated with LLOMe for 6hrs before being fixed with 4% PFA.

### Immunofluorescence assay and confocal microscopy

Post fixation with 4% PFA, cells were permeabilized with 0.1% TritonX-100 in PBS for 20 minutes. Cells were then washed once with PBS followed by incubation with primary antibody for 1hr at room temperature. The primary antibodies that were used were: Galectin 8 (1:1000; catalog no. 45586S; Cell signaling), CVB3 VP1 (1:500; catalog no. MAB948; Millipore), dsRNA (1:1000; catalog no. Ab00460.23.0; Absolute Antibody). After primary antibody, cells were washed three times in PBS for 5 minutes each followed by secondary antibody (Goat anti-Mouse Alexa Fluor 488; catalog no. A-11001; Invitrogen) (Goat anti-Mouse Alexa Fluor 647; catalog no. A-21245; Invitrogen) (Goat anti-Rabbit Alexa Fluor 594; catalog no. A-11012; Invitrogen) for 30 minutes at room temperature. Cells were washed three times followed by a wash in PBS-DAPI (1µg/mL; catalog no. 62248; Thermo Scientific) then mounted with vectashield vibrance (catalog no. H-1700-10; Vector Labs). Slides were imaged on a Zeiss LSM980 Laser scanning confocal, using identical acquisition settings across conditions within each experiment. Five fields were imaged per condition per experiment, for two independent experiments for quantifications.

### Image analysis and statistics

Images were analyzed with a Fiji macro where nuclei were segmented from DAPI (Gaussian blur, Otsu threshold, watershed). Each nucleus was assigned a cell territory by Voronoi partitioning. Nuclear regions were excluded from all measurements as GFP and VP1 signals were cytoplasmic. The GFP channel was background-subtracted, and the puncta were detected with a difference of Gaussian filter using a threshold of 10 gray levels. Cells were analyzed only if they showed split-GFP signal. In CVB infected samples, only VP1-positive cells were included. To avoid treating cells from the same image as independent, cell values were averaged per image and statistics were calculated on these image means, with the two independent experiments kept separate. Conditions were compared by a two-way ANOVA with Tukey’s multiple comparisons test.

### Suckling pup infections with CVB3

Seven-day old mice were inoculated by the oral route with 1e6 PFU of CVB3. Oral gavage infections were performed using a 1mL disposable syringe and a 24 gauge round tipped feeding needle (catalog no. NC9247204; Fisher Scientific) in 50µl of PBS. Mice were euthanized 2 days post inoculation and tissues were harvested for plaque assay. Briefly, tissues were collected in 600µl of DMEM and homogenized with a single 3.5mm stainless steel UFO bead in a Bullet Blender (NextAdvance) for 2-3 minutes. All tissues were weighed before homogenization. Samples were centrifuged for 5 minutes at 10,000xg and supernatant was transferred to a new tube. Samples were frozen at -80°C until plaque assay. For plaque assay, samples were thawed at room temperature and serially diluted.

### Organoid isolation and passaging

Murine intestinal crypts were isolated using a protocol adapted from the protocol of Stem Cell Technologies and described previously^75^. Briefly, intestines were isolated from two 6-week-old mice, and connective tissue was removed. Intestines were opened longitudinally, rinsed thoroughly with PBS, cut into 5-mm segments, and washed further with a 10mL serological pipette until the PBS was clear. Washed intestinal pieces were treated with Gentle Cell Dissociation Reagent (catalog no. 07174; Stem Cell Technologies) for 15 minutes at room temperature, and crypts were liberated by vigorous pipetting in 0.1% BSA using a 10mL serological pipette. The suspension was filtered through a 70 µm strainer, and the flowthrough centrifuged at 300xg for 5 min. Pellets were resuspended in Matrigel (catalog no. 356231; Corning), and 40 µL of crypt-containing Matrigel “domes” was plated into each well of a 24-well plate (catalog no. 3526; Corning), placed in a 37°C incubator to prepolymerize for ∼3 min, turned upside down to ensure an equal distribution of the isolated cells in domes for another 10 min, and then carefully overlaid with 500 µL IntestiCult organoid growth medium (catalog no. 06005; Stem Cell Technologies) supplemented with 1% penicillin/streptomycin, 50 µg/mL gentamicin, and 0.2% amphotericin B, containing Y-27632 (Rock inhibitor; Sigma). Medium was changed every 48 h, and Y-27632 was removed after the first medium change.

Confluent organoids were passaged by manually disrupting Matrigel domes with a P1000 tip in PBS and centrifuging at 400xg for 5 minutes. Pellets were resuspended in TrypLE (catalog no. 12605010; Invitrogen), incubated in a 37°C water bath for 8 min, then quenched with DMEM containing 10% FBS and centrifuged again. Cells were resuspended in Matrigel, plated as 40µl domes per well in a 24 well plate, and allowed to solidify at 37°C for 10 minutes before adding organoid growth medium. For infections, passaged organoids were seeded onto a 24 well plate precoated with 15µl of Matrigel, that had solidified for 30 min and allowed to differentiate for 5 days prior to infection.

### Organoid infections

Organoids plated on Matrigel coating as described above were allowed to differentiate for 5 days, with IntestiCult organoid growth medium being replaced every 48 h. For infections, wells were infected with 5e6 PFU of NR-incorporated virus, generated as described above. Virus was preadsorbed for 1 h at 16°C, organoids were washed three times with PBS, and medium was replaced. Infections were initiated by shifting organoids to 37°C. At 6 hpi, organoids were exposed to light for 20 min to render intact viral particles noninfectious, and supernatants were harvested at the times indicated.

### AI-assisted tools

Claude (Anthropic, Sonnet 5.5) was used to draft a Fiji/ImageJ macro to quantify split GFP images under author direction and reviewed and edited by the authors. ChatGPT and Codex (OpenAI, GPT-6.1) was also used for routine edits to grammar and syntax. The authors take full responsibility for analyses and interpretation.

**Supplementary Figure S1.**
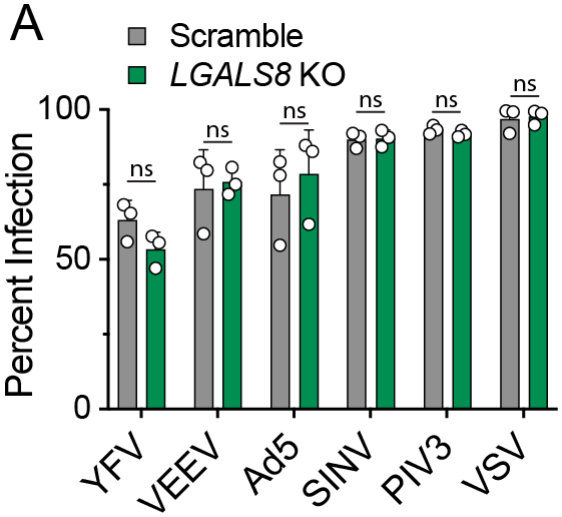
**(A)** A549 scramble or *LGALS8* KO cells infected with YFV-Venus (MOI 0.1, 24hrs), VEEV-GFP (MOI 2, 8hrs), Ad5-GFP (MOI 0.1, 24hrs), SINV-GFP (MOI 1, 24hrs), PIV3-GFP (MOI 1, 24hrs), VSV-GFP (MOI 2, 8 hrs) and quantified by flow cytometry.

**Supplementary Figure S2.**
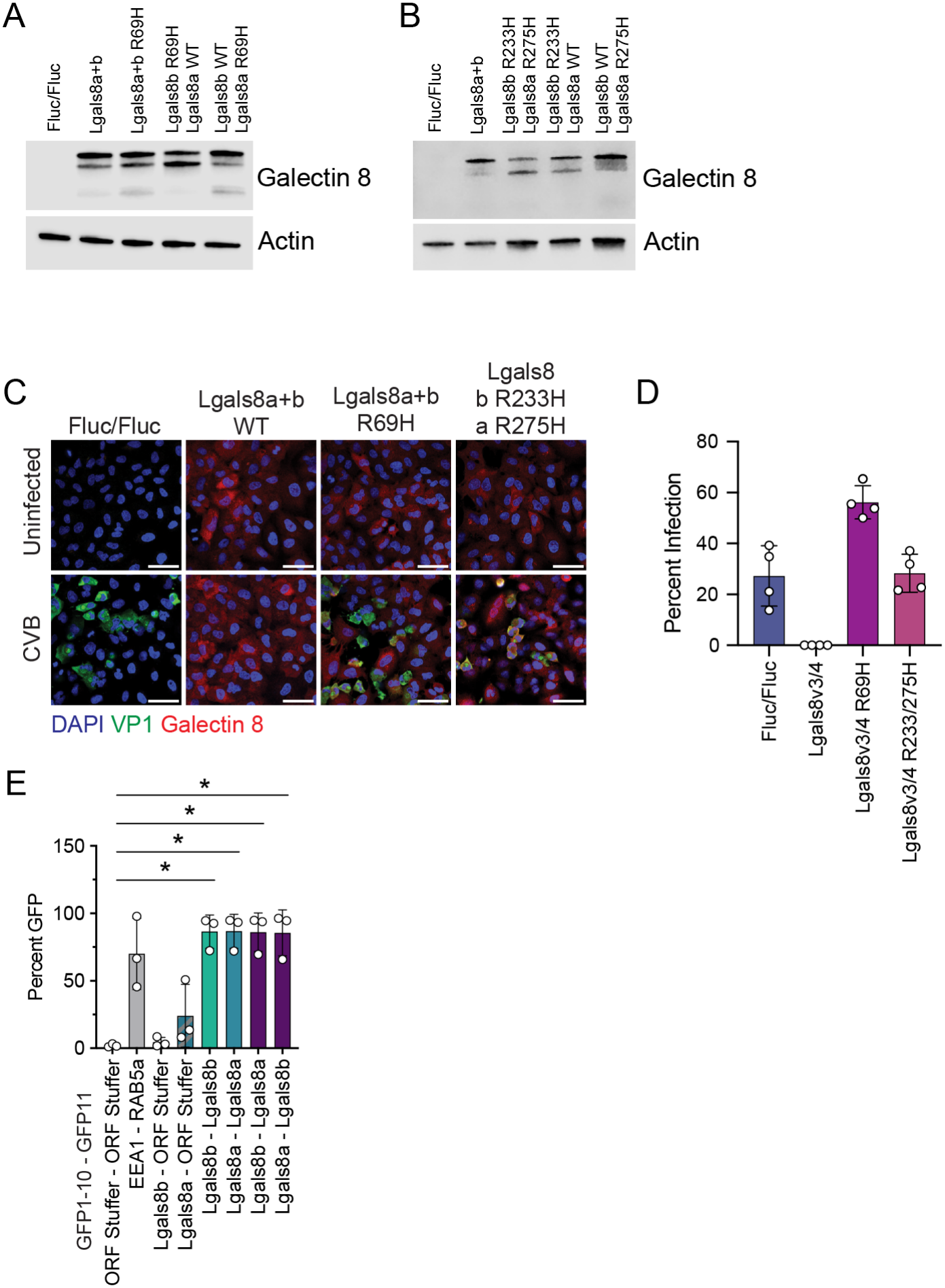
**(A)** A549 *LGALS8*-targeted cells were transduced with either Fluc, *LGALS8a+b, LGALS8a+b R69H, LGALS8a R69H/LGALS8b* WT, *or LGALS8a* WT*/ LGALS8b R69H*. Cells were collected for western blot to compare expression levels of galectin 8. **(B)** A549 *LGALS8*-targeted cells were transduced with either Fluc, *LGALS8a+b, LGALS8a+b R233/275H, LGALS8a R233H/LGALS8b* WT, *or LGALS8a* WT*/ LGALS8b R275H*. Cells were collected for western blot to compare expression levels of galectin 8. **(C)** A549 *LGALS8*-targeted cells overexpressing Fluc, *LGALS8a+b, LGALS8a+b R69H*, or *LGALS8a+b R233/275H* were infected with CVB3 MOI 2. At 24hrs post infection, cells were fixed and stained with antibodies to enterovirus VP1 and galectin 8. **(D)** Three replicates of the staining and imaging were performed and 100 cells per replicate (300 total) were quantified for percent of cells infected. **(E)** A549 *LGALS8*-targeted cells were transduced with each split GFP construct for 48hrs followed by flow cytometry analysis for GFP expression.

**Supplementary Figure S3.**
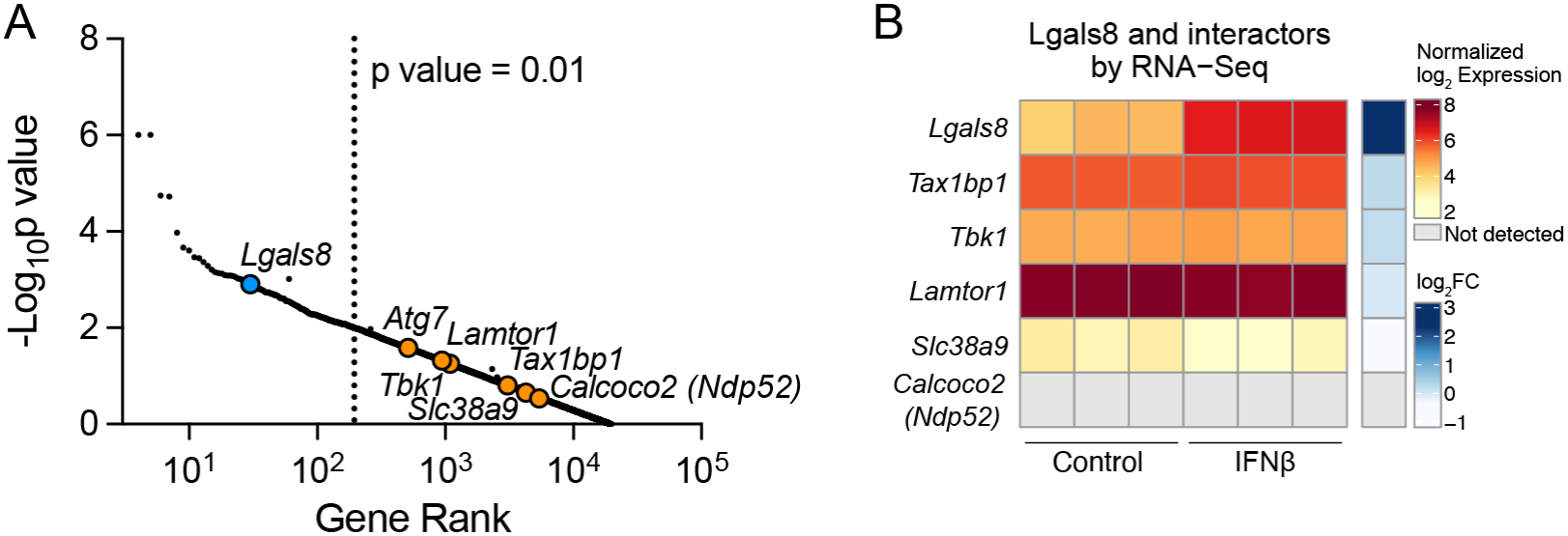
**(A)** Replotting of the CRISPR/Cas9 screening results to highlight galectin 8 as a hit and published galectin 8 interacting partners as non-significant hits in the screen. Genes are plotted by the gene rank from the MAGeCK analysis and the negative log_10_ p value. **(B)** Heatmap of expression values from RNAseq of galectin 8 interacting partners.

**Supplementary Figure S4.**
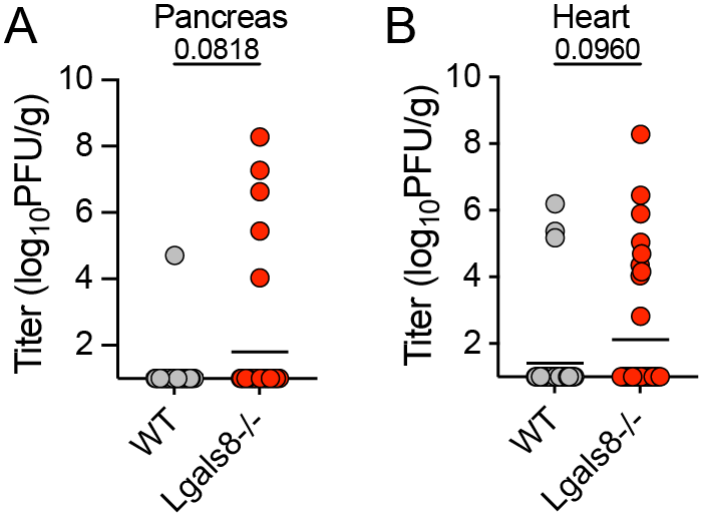
7-day old *Lgals8*^+/+^ and *Lgals8*^-/-^ pups were infected by the oral route with 1e6 PFU of CVB3 and tissues were harvested at 48hrs post inoculation pancreas **(A)** and heart **(B)**. Statistics were performed with a Mann-Whitney test.

